# Loss of Basal Body Function and Cilia Homeostasis in Acquired Respiratory Ciliopathies

**DOI:** 10.64898/2026.12.14.773992

**Authors:** Maneesha Pandey, Jiehong Pan, Didier Hodzic, Tao Huang, Omar Osorio, Ewa Langner, Amjad Horani, Susan K. Dutcher, Jennifer Alexander-Brett, Steven L. Brody, Moe R. Mahjoub

**Affiliations:** Department of Medicine (Nephrology Division), Washington University in St Louis.; Department of Medicine (Pulmonary Division), Washington University in St Louis.; Department of Internal Medicine (Nephrology Division), University of Texas Southwestern Medical Center, Dallas, TX; Department of Pediatrics, Washington University in St Louis.; Department of Genetics, Washington University in St Louis.; Department of Cell Biology and Physiology, Washington University in St Louis.

**Keywords:** Basal bodies, ciliopathies, Interleukin-13, multiciliated cells, COPD, asthma

## Abstract

Multiciliated cells (MCC) contain hundreds of motile cilia that generate fluid flow essential for airway, brain, and reproductive functions. The half-life of airway MCC is long, roughly 6-12 months, dictating the need for strict homeostatic programs to preserve cilia ultrastructure and motility. Importantly, loss of cilia maintenance resulting in short or absent cilia is observed in motile ciliopathy patients with acquired and genetic airways diseases. While mechanisms of cilia assembly are widely studied, the processes for cilia maintenance in mature MCC are unknown. Here, we define a key role for basal bodies (BB) in the regulation of cilia homeostasis. We show that loss of ciliary homeostasis in airway tissues from patients with asthma and COPD is characterized by the unexpected disruption of BB proteins from their normal positions and translocation to the cytoplasm. We observed similar effects on BB proteins in a mouse model of asthma and in human airway epithelial cell cultures treated with inflammatory stimuli. To further establish the role of BB in regulation of cilia homeostasis, we conditionally deleted ciliopathy protein Cep120 in adult mice with fully developed MCC, as well as *in vitro* MCC culture. In each model, Cep120 depletion caused changes in BB composition and anchoring, leading to defective cilia ultrastructure and ultimately loss of cilia, similar to the human disease tissues. *In vivo*, these defects led to changes in lung morphology including mucous cell metaplasia and peri-bronchial inflammation, consistent with patient clinical presentations. These results indicate that BB act as essential hubs regulating motile cilia homeostasis in healthy mature MCC that are interrupted in acquired airway ciliopathies.

## Introduction

Multiciliated cells are specialized epithelia that line the respiratory tract, brain ventricles and the female and male reproductive organs. Each cell contains between 30-500 motile cilia (Mahjoub *et al*, 2022; Nanjundappa *et al*, 2019; Ortiz-Alvarez & Al Jord, 2026) that move fluid over the cell surface, propelling mucus in the airways, cerebral spinal fluid in the brain ventricles, and ovum/sperm in the reproductive tracts (Rayamajhi & Roy, 2025; Spassky & Meunier, 2017; Zhu, 2025). The essential roles of motile cilia in MCC are validated by the genetic ciliopathies like Primary Ciliary Dyskinesia (PCD) whose hallmark is chronic lung disease due to impaired airway clearance, as well as hydrocephalus and infertility (Barber & Ferkol, 2026; Jones & Roy, 2026). In health, motile cilia function must be sustained since the turnover of MCC in the human airway is about 6-12 months (Rawlins & Hogan, 2008; Tsao *et al*, 2009). In the brain, multiciliated ependymal cells are formed early during development, with minimal replacement during aging or after injury (Luo *et al*, 2008; Luo *et al*, 2015; Roberson *et al*, 2020; Spassky *et al*, 2005). This mandates the presence of active cellular programs for the maintenance of motile cilia structure and function during tissue homeostasis at steady state.

In contrast, cilia dysfunction is acquired in some airway diseases (Cokugras *et al*, 2001; Gohy *et al*, 2019; Tilley *et al*, 2015), which results in decreased airway clearance (Bustamante-Marin & Ostrowski, 2017; Hill *et al*, 2022; Jesenak *et al*, 2023) and mucus plugging (Dunican *et al*, 2018; Dunican *et al*, 2021; Everman *et al*, 2024; Huang *et al*, 2024; Mettler *et al*, 2023; Mikami *et al*, 2023), causing increased morbidity and mortality. Decreased cilia number, beat frequency, length, and altered morphology are reported in cells from patients with asthma, COPD, chronic rhinosinusitis, pulmonary fibrosis, and by alcohol (Price *et al*, 2018; Price *et al*, 2019; Wyatt *et al*, 2012), though ciliary ultrastructural change similar to those seen in PCD are not noted (Chen *et al*, 2006; Cutz *et al*, 1978; Gudis *et al*, 2012; Horani *et al*, 2016; Kim *et al*, 2022; Petit *et al*, 2023; Raby *et al*, 2023; Thomas *et al*, 2021; Yaghi *et al*, 2012). Mechanistically, the gap between understanding common acquired and genetic ciliopathies is widening as genetic research has accelerated. Factors that may impact cilia homeostasis in acquired ciliopathies are chronic inflammation, oxidative stress, and possibly genetic risk. Ciliostasis and toxicity from environmental exposure, cigarette smoke, and oxidants result in decreased ciliary protein expression (Feng *et al*, 2026; Leopold *et al*, 2009). *In vitro*, inflammatory mediators decrease ciliated cell differentiation, with increased mucous (goblet) cell formation (Gray *et al*, 2004; Kikuchi *et al*, 2004; Pezzulo *et al*, 2019; Simoes *et al*, 2021). Autophagy (“ciliophagy”) is active when motile cilia shorten after exposed to smoke or oxidants (Cloonan *et al*, 2014; Lam *et al*, 2013), providing one disease mechanism. We do not yet understand the essential requirements for prolonged cilia maintenance, or how it is interrupted in acquired airway diseases.

Cilia are dynamic organelles that are constantly in flux. Over the past ∼20 years, the mechanisms involved in cilia assembly have been characterized across multiple cell types (Arora *et al*, 2023; Lyu *et al*, 2024; Ott *et al*, 2026; Wang & Dynlacht, 2018). Cilia are templated by basal bodies (BB), which are required for cilia assembly. It is now evident that BB also play a critical role in homeostasis of primary, non-motile cilia. Specifically, ciliogenesis is dependent on key functions provided by the BB: (1) a templating site for assembly of the ciliary axonemes; (2) a nucleating site to assemble the cytoplasmic cytoskeleton (microtubules, actin, intermediate filaments) that provide structural support for cilium extension and function; (3) a docking site for Intraflagellar Transport (IFT) to ferry cargo into and out of the cilium; and (4) a sorting site for recruitment and retention of cilia-bound vesicles and protein complexes (Burke *et al*, 2014; Cajanek *et al*, 2025; Choi *et al*, 2026; Deane *et al*, 2001; Kumar & Reiter, 2021; Lacey & Pigino, 2025; Lechtreck, 2022; Lechtreck, 2015; Li & Ran, 2024; Lyu *et al*, 2026; Park *et al*, 2008). The latter three BB functions must remain intact for cilia primary maintenance. Importantly, mutations that disrupt any of these BB functions in regulating cilia homeostasis leads to human pathologies (Goundiam & Basto, 2021; Mansour *et al*, 2021; Meyer-Gerards & Bazzi, 2024; Qi & Zhou, 2021; Ryniawec & Rogers, 2021; Wu *et al*, 2021; Zhao *et al*, 2021; Zhou *et al*, 2026).

In multiciliated cells, the mechanisms of BB biogenesis during development have been well-studied (Lyu *et al*., 2024; Mahjoub *et al*., 2022; Ortiz-Alvarez & Al Jord, 2026; Rayamajhi & Roy, 2025; Spassky & Meunier, 2017; Zhu, 2025). The key role of basal bodies in airway MCC is also evident from studies of genetic lung disease. For example, human variants in transcription factors *MCIDAS* and *CCNO* disrupt BB biogenesis and are causative in PCD (Boon *et al*, 2014; Wallmeier *et al*, 2014). Similarly, mutations in *FOXJ1* result in a failure to dock BB and cause airway disease (Wallmeier *et al*, 2019). Meanwhile, variants in several BB genes (*CEP120*, *CEP164*, *CBY1*, others) whose deficiency disrupts BB function, also cause motile ciliopathies (Devlin *et al*, 2023; Roosing *et al*, 2016; Shaheen *et al*, 2015; Voronina *et al*, 2009). In contrast, nothing is known about the events for continuous BB function required for cilia homeostasis in the mature MCC, nor the consequences of its loss in disease.

We have made the unexpected discovery that BB structure and function are significantly disrupted in acquired ciliopathies such as COPD and asthma. Interestingly, cilia disorientation (a BB phenotype) has been previously reported (Jesenak *et al*., 2023) in COPD cells, and transcriptional analysis of >500 COPD lungs identified that some BB genes are distinctly impacted (Perotin *et al*, 2021). We demonstrate that in airway tissues from patients with asthma and COPD, there is loss of ciliary homeostasis corresponding with loss of BB from their normal positions and their translocation to the cytoplasm. We observed similar effects on BB protein upon loss of cilia maintenance in a mouse model of asthma, and in human airway epithelial cell cultures treated with inflammatory stimuli that induce loss of cilia homeostasis. Conditional depletion of Cep120 in adult mice with fully developed MCC caused changes in BB composition and anchoring, leading to defective cilia ultrastructure and ultimately loss of cilia, similar to the human disease tissues. The loss of BB and cilia homeostasis led to morphological changes in mouse airway *in vivo*. Collectively, our results indicate that BB act as multifunctional hubs to regulate the assembly and turnover of protein complexes essential for cilia homeostasis in mature MCC, and that these BB functions are impaired in acquired airway ciliopathies.

## Results

### Dissociation of BB and loss of cilia homeostasis in human airway diseases

To determine whether BB structure or composition is disrupted in acquired respiratory ciliopathies, we examined immunofluorescence and transmission electron micrographs (TEM) of lung tissues from normal donors and patients with end stage COPD (former smokers) with mucous cell metaplasia and mucus plugs (**Fig. 1A**). It is well-established that cilia are disrupted (e.g., length and cilia beat frequency decreased) in asthma and COPD lungs, attributed to cytokine-mediated effects, cigarette smoke, and increased mucus production (Bustamante-Marin & Ostrowski, 2017; Gohy *et al*., 2019; Hill *et al*., 2022; Jesenak *et al*., 2023; Kim *et al*., 2022; Laoukili *et al*, 2001; Tilley *et al*., 2015). In healthy lungs, normal ciliated cells contained BB that were uniformly distributed and tightly docked at the apical surface (**Fig. 1A**, white arrows). In contrast, MCC from COPD specimens displayed a significant fraction of BB mislocalizing within the cytoplasm, well below the layer of the apically docked BB (**Fig. 1A-B**). These “undocked” BB were not observed only in newly differentiating cells, but in mature MCC, and showed disorientation (**Fig. 1A**, COPD-a). In some cells we noted clusters of BB within the cytoplasmic compartment (**Fig. 1A**, COPD-b, arrowheads). These changes in localization indicate that basal body function and cilia maintenance had failed in the airways of COPD patients.

**Figure 1:**
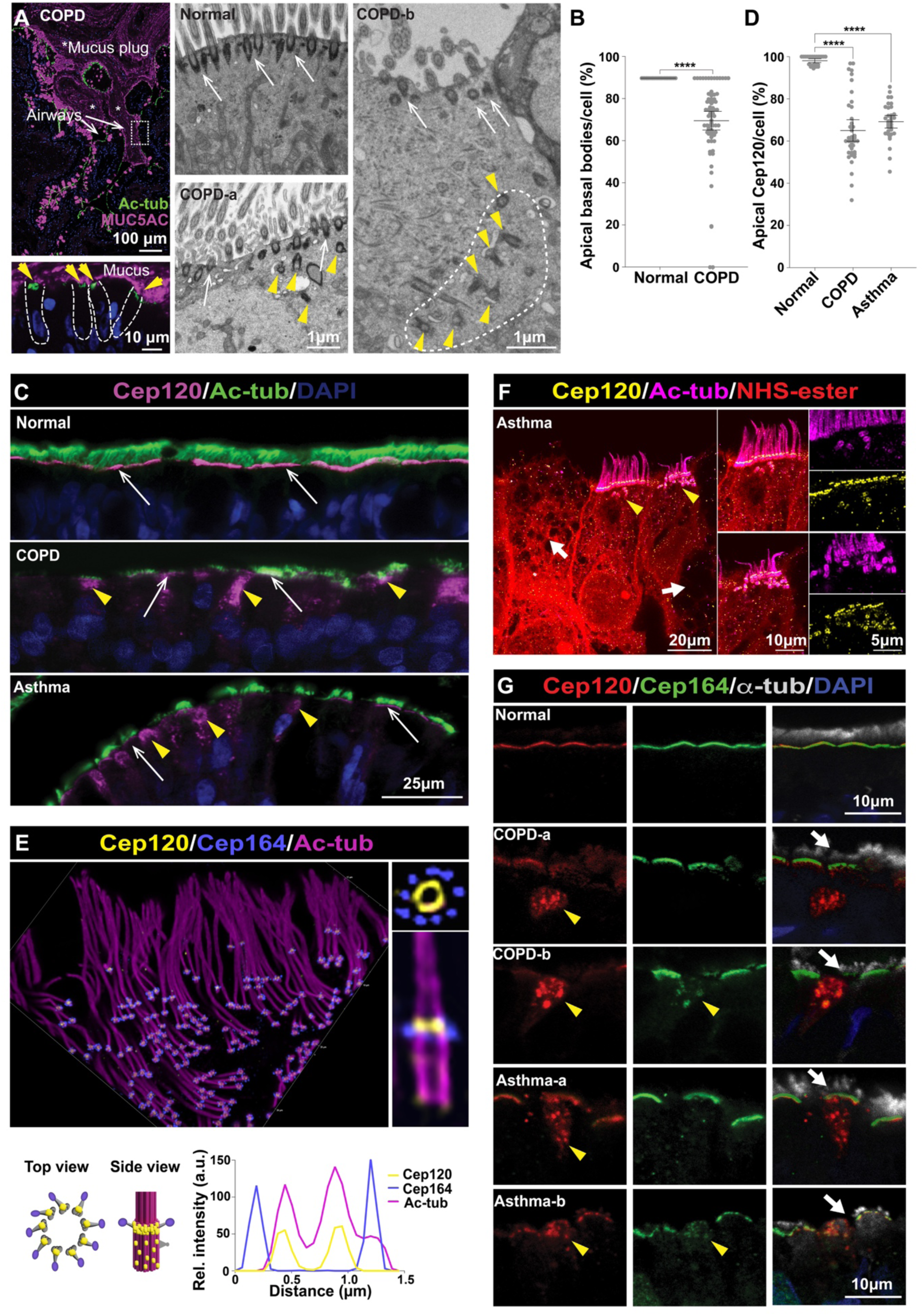
Basal body dysfunction in airway diseases. **A.** Immunofluorescence staining of lung section from individual with COPD, showing large airway mucus plugs (*), secreted mucin (MUC5AC) and cilia (acetylated tubulin). Inset highlights loss of cilia and short cilia (arrowheads) in MCC next to the mucus plug. Right panel: Representative TEM images of lung section from a healthy individual showing normally docked BB (white arrows). In COPD, some BB are undocked and misplaced (yellow arrowheads) in what appears as a cytoplasmic compartment (dashed lines). **B.** Quantification of basal body apical-basal localization in MCC analyzed from TEM images. N= 29 (normal) and 71 (COPD) cells from 3 lungs each. **C.** Immunofluorescence staining of lung tissues from normal, COPD, and fatal asthma for basal bodies (Cep120), cilia (acetylated tubulin) and nuclei (DAPI). White arrows: normal BB location at apical surface; yellow arrowheads: mislocalized cytoplasmic BB. **D.** Quantification of apical Cep120 distribution in MCC. Normal (N=25 cells from 2 lungs), fatal asthma (N=39 cells from 3 lungs) and end-stage COPD (N=34 cells from 3 lungs) **E.** Immunofluorescence image of 4x expanded (U-ExM) cultured human tracheal epithelial cell immunostained for Cep120, Cep164 (distal appendages), and acetylated tubulin (cilia). Intensity profile graph shows overlap of Cep120 and acetylated tubulin. **F.** Immunofluorescence image of 4x expanded asthma lung sections immunostained for Cep120, acetylated tubulin (cilia), and NHS-ester dye (pan protein label). Yellow arrows: mislocalized basal bodies; white arrows: secretory cells. **G.** Immunofluorescence staining of lung tissues from normal, COPD, and fatal asthma for basal bodies (Cep120), distal appendages (Cep164), cilia (acetylated tubulin) and nuclei (DAPI). White arrows: normal BB location at apical surface; yellow arrowheads: mislocalized cytoplasmic BB. Statistical significance was determined by two-tailed Welch’s *t* test and 1-way Anova. \*\*\*\**p*<0.0001.

Several studies have identified essential BB-dependent roles in homeostasis of primary, non-motile, cilia and identified factors that regulate this maintenance function (Betleja *et al*, 2018; Galati *et al*, 2018; Joseph *et al*, 2018; Li & Ran, 2024; Mansour *et al*., 2021). However, it is unknown if these BB proteins play similar roles in regulation of motile cilia homeostasis. One such protein is Cep120, whose role in BB-dependent maintenance of primary cilia homoeostasis is well established (Betleja *et al*., 2018; Joseph *et al*., 2018). In MCC, Cep120 localizes to nascent centrioles and is essential for their formation during early differentiation (Mahjoub *et al*, 2010). However, unlike other centriole assembly factors (e.g., Deup1, Plk4, Cep152, Sas6, CPAP) Cep120 persists at high levels in the mature MCC stage (Hoh *et al*, 2012; Mahjoub *et al*., 2010; van Grinsven *et al*, 2026; Zhao *et al*, 2013). Thus, we used Cep120 as an initial marker to examine the status of BB in airway MCC of normal, and patients with COPD and asthma. In healthy lungs, Cep120 localized specifically to the BB region of the MCC, aligned with the apical domain of the cytoplasm, just beneath the cilia (**Fig. 1C-D**). In COPD and asthma, this tight apical localization was drastically altered (**Fig. 1C-D**). In contrast, the diseased MCC contained cytoplasmic aggregates of Cep120 in conjunction with short, sparse cilia (**Fig. 1C**). These results are consistent with the cytoplasmic aggregation of basal bodies observed by TEM (**Fig. 1A-B**) and suggest that Cep120 is an early indicator of this dysfunction. To refine the localization of Cep120 at BB in mature MCC, we used expansion microscopy (Gambarotto *et al*, 2019; Langner *et al*, 2024; Sahabandu *et al*, 2019). Cep120 was distributed along the proximal-distal axis and circumference of BB microtubules (**Fig. 1E**), as we and others previously described (Joseph *et al*., 2018; Lin *et al*, 2013; Mahjoub *et al*., 2010). Of note, we found an enrichment of Cep120 at the distal end of the BB, adjacent to the distal appendages (**Fig. 1E**), which are required for BB docking at the apical cell membrane. Analysis of 4x expanded asthma lung samples also highlighted the dissociation of Cep120 from the BB at the apical surface of mature MCC, and accumulation of protein aggregates and BB structures in the cytoplasm of transdifferentiating cells (**Fig. 1F**). Of note, disease-causing mutations in Cep120 lead to loss of distal appendages in primary ciliated cells, ultimately resulting in loss of cilia function (Joseph *et al*., 2018; Wu *et al*, 2014).

Hence, we analyzed the localization of a distal appendage component, Cep164 (Graser *et al*, 2007; Siller *et al*, 2017) in normal and diseased lungs. Cep120 and Cep164 co-localized at the apical surface of MCC in normal lungs (**Fig. 1G**). In COPD and asthma airways, Cep164 was mis-localized and aggregated in the cytoplasm along with Cep120 (**Fig. 1G**, COPD-a, COPD-b; Asthma-a, Asthma-b). However, it is most likely that cytoplasmic aggregation of Cep120 precedes the apical loss of Cep164 since we observed many cells in which Cep120 was aggregated in the cytoplasm, yet Cep164 was not (**Fig. 1G**). These results suggest that, in diseased lungs, Cep120 dissociation from BB is an early step in the cilia disassembly process, which is then followed by uncoupling of the BB body from the apical surface and translocation to the cytoplasm.

### Inducing loss of cilia homeostasis disrupts BB composition and structure

The airway environment in asthma and COPD is enriched in inflammatory cytokines IL-1β, IL-4, IL-13, IL-17, and oxidants. Previous studies have demonstrated that *in vitro* exposure of these stimuli to basal cells impairs differentiation, often preventing multiciliogenesis (Gray *et al*., 2004; Kikuchi *et al*., 2004; Kobayashi *et al*, 1992; Pezzulo *et al*., 2019; Price & Sisson, 2019). Pathologically, these stimuli are more likely to be upregulated in airways with mature cells, but whether they lead to loss of cilia homeostasis, or impact BB function in mature MCC has not been addressed. We treated well-differentiated primary human tracheobronchial epithelial cultures (ALI >28 days) with IL-13 or H_2_O_2_ (**Fig 2A**), stimuli which are implicated in the induction of ciliary disassembly in COPD and asthma (Gohy *et al*., 2019; Laoukili *et al*., 2001). Treatment with IL-13 (7 days) and H_2_O_2_ (18 hours) resulted in progressive loss of cilia homeostasis in mature MCC, resulting in cells with short and sparse cilia (**Fig 2A,B**). We also observed morphological changes in basal body proteins, which appeared disorganized and formed globular structures in MCC (**Fig. 2C,D**). Notably, we observed rapid changes in Cep120 expression and localization upon induction of cilia disassembly. Cep120 levels at basal bodies initially increased suggesting altered protein stability (**Fig. 2E,F**) and formed cytoplasmic aggregates consistent with those observed in diseased lung tissues (**Fig. 1C and G/H**). However, expression of Centrin, which is present in the lumen of centrioles (Laoukili *et al*, 2000), was not significantly affected (**Fig. S1A,B**), suggesting that not all BB proteins are impacted in the same way.

**Figure 2:**
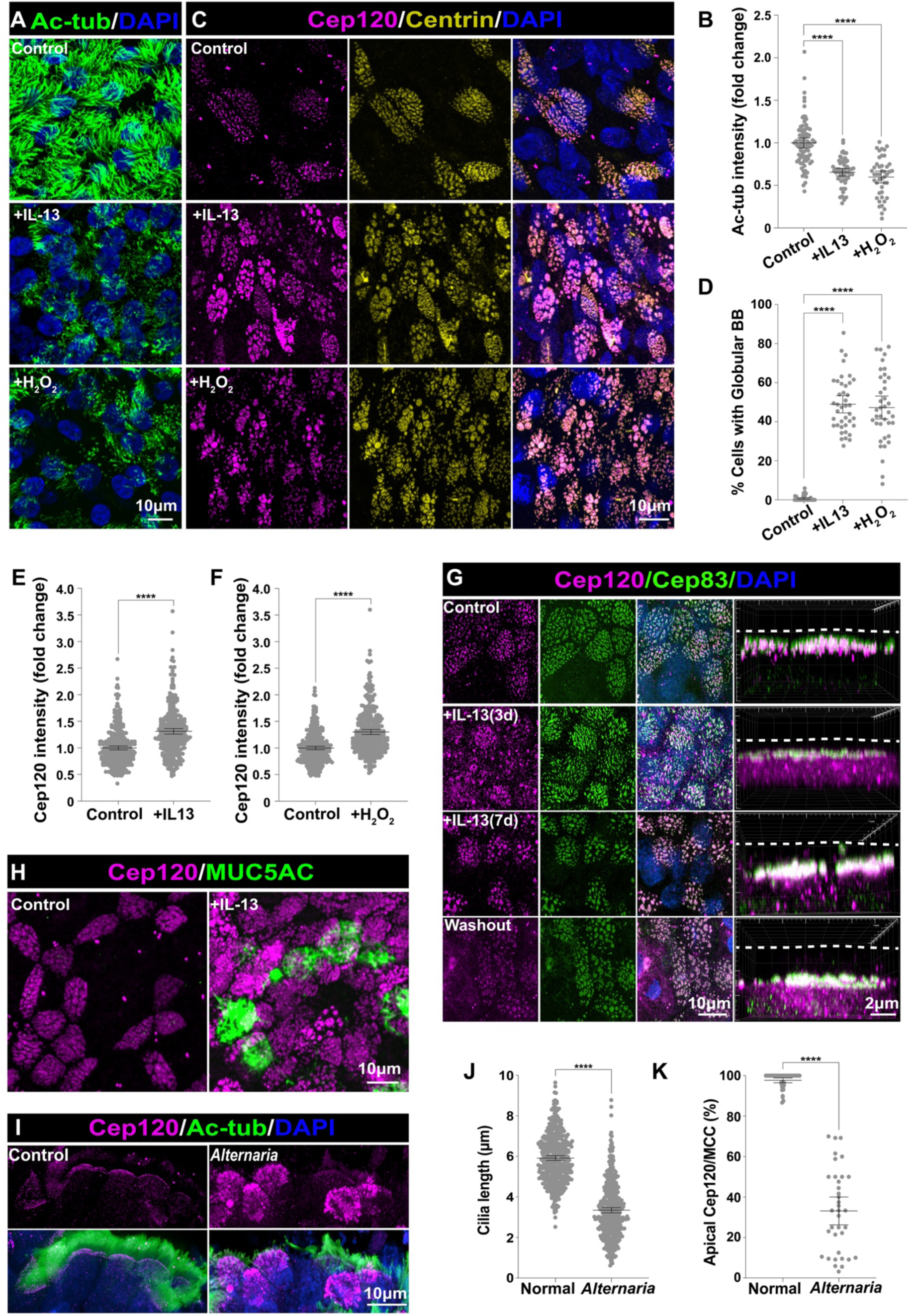
Inducing loss of cilia homeostasis disrupts basal body organization. **A.** Immunofluorescence staining of mature hTEC (>ALI 30) treated with IL-13 (7 d) or H_2_O_2_ (18 h) for cilia (acetylated tubulin) and nuclei (DAPI). **B.** Quantification of acetylated tubulin fluorescence intensity per unit area from control (N=84 fields), IL-13 (N=56 fields) and H_2_O_2_ (N=44 fields) treated cells. **C.** Immunofluorescence staining of mature hTEC (>ALI 30) treated with IL-13 (7 d) or H_2_O_2_ (18 h) for basal body proteins Cep120 and Centrin, as well as nuclei (DAPI). **D.** Percentage of MCCs containing globular basal body protein aggregates from C. Control (N=1952 cells from 42 fields), IL-13 (N=1665 cells from 40 fields) and H_2_O_2_ (N=1253 cells from 38 fields). **E-F.** Quantification of expression levels of Cep120 per cell from C. Control (N=352 cells) and IL-13 (N=331 cells), control (N=337 cells) and H_2_O_2_ (N=338 cells). **G.** Immunofluorescence images of mature hTEC (>ALI 30) treated with IL-13 for 3 days, 7 days, and 7 days after IL-13 washout. Samples were immunostained for basal bodies (Cep120), distal appendage (Cep83) and nuclei (DAPI). Dashed line indicates apical surface in a 3D volume view. **H.** Immunofluorescence image of mature hTEC (>ALI 30) treated with IL-13 for 7d then stained for basal bodies (Cep120) and secreted mucin (MUC5AC). **I.** Immunofluorescence staining of lung sections from 5 months old wildtype mice treated with five intranasal doses of *Alternaria alternata* spores over 10 days. Sections were immunostained for basal bodies (Cep120), cilia (acetylated tubulin) and nuclei (DAPI). **I-K.** Quantitation of cilia length from lung sections in H. (control: N=441 cells from 3 lungs, *Alternaria*: N=457 cells from 3 lungs) and apical Cep120 localization (control: N=577 cells from 41 fields from 3 lungs, *Alternaria*: N=348 cells from 36 fields from 3 lungs). Statistical significance was determined by two-tailed Welch’s *t* test and 1-way Anova from 3 independent experiments. \*\*\*\**p*<0.0001.

Indeed, immunostaining for distal appendage component Cep83 showed that mislocalization of Cep120 and its cytoplasmic aggregation is already evident after 3 days of IL-13 exposure and precedes the dissociation of Cep83, again highlighting a stepwise order of BB disassembly (**Fig 2G**). We then treated cells with IL-13 for 7 days, removed the stimulus, then examined the cells one week later. The defects in Cep120 and Cep83 localization were still evident (**Fig. 2G**), indicating that simply removing the pathologic stimulus is not sufficient to reverse or correct the basal body associated defects once they have occurred. Finally, we found that some cells with cytoplasmic aggregates of Cep120 were undergoing transdifferentiation as shown by co-expression of MUC5AC (Turner *et al*, 2011; Tyner *et al*, 2006; Zaragosi *et al*, 2020) indicative of an abnormal, stressed MCC state (**Fig. 2H**).

To further confirm the *in vivo* changes in basal body protein composition we observed during the loss of ciliary homeostasis *in vitro*, we used airway delivery of *Alternaria alternata* spores, which are known to induce type 2 (T2) airway inflammation and mucous cell metaplasia in mice (Causton *et al*, 2018; Daines *et al*, 2021; Katz-Kiriakos *et al*, 2021). We compared airway epithelial changes in control mice with those exposed to *Alternaria* spores for 10 days. Consistent with prior reports, airway cells of spore-exposed mice exhibited robust mucous cell metaplasia marked by expression of MUC5AC, which was negligible in controls (**Fig S1C,D**). Cilia length in mature MCC was significantly reduced (**Fig. 2I,J**) signifying loss of cilia homeostasis. These MCC lost the apical BB-associated pool of Cep120, instead accumulating in the cytoplasm (**Fig 2I,K**). These data suggest that inflammatory stimuli causing loss of ciliary maintenance alter the expression and distribution of BB-associated proteins in mature MCC.

### Depletion of Cep120 *in vitro* disrupts BB composition and results in loss of ciliary homeostasis

Our results suggest the dissociation of Cep120 is an early step in the disengagement of basal bodies from the apical surface and subsequent loss of ciliary homeostasis. Hence, we used Cep120 as molecular handle to directly probe the role of BB in the maintenance of cilia in mature MCCs. We previously used Fluorescence Recovery After Photobleaching (FRAP) assays to show that Cep120 localization at basal bodies of primary ciliated cells is very dynamic, with roughly half of the protein pool exchanged within 5 min (Mahjoub *et al*., 2010). Cep120 remains highly expressed in mature MCC (Fig. 1-2 and (Mahjoub *et al*., 2010)), suggesting that it may also be dynamic at BB of these cells. To test this, we transduced basal cells with lentivirus expressing Cep120-mApple, then performed FRAP of the fluorescently tagged protein at BB of mature hTEC (ALI ≥ d 28). There was rapid recovery of Cep120 fluorescence, with roughly 50% recovery observed after 15 min (**Fig. 3A,B**). This result indicates that Cep120 is continuously expressed and delivered to BB of mature hTEC, and that conditional deletion of the gene in mature MCC would result in loss of Cep120 protein.

**Figure 3:**
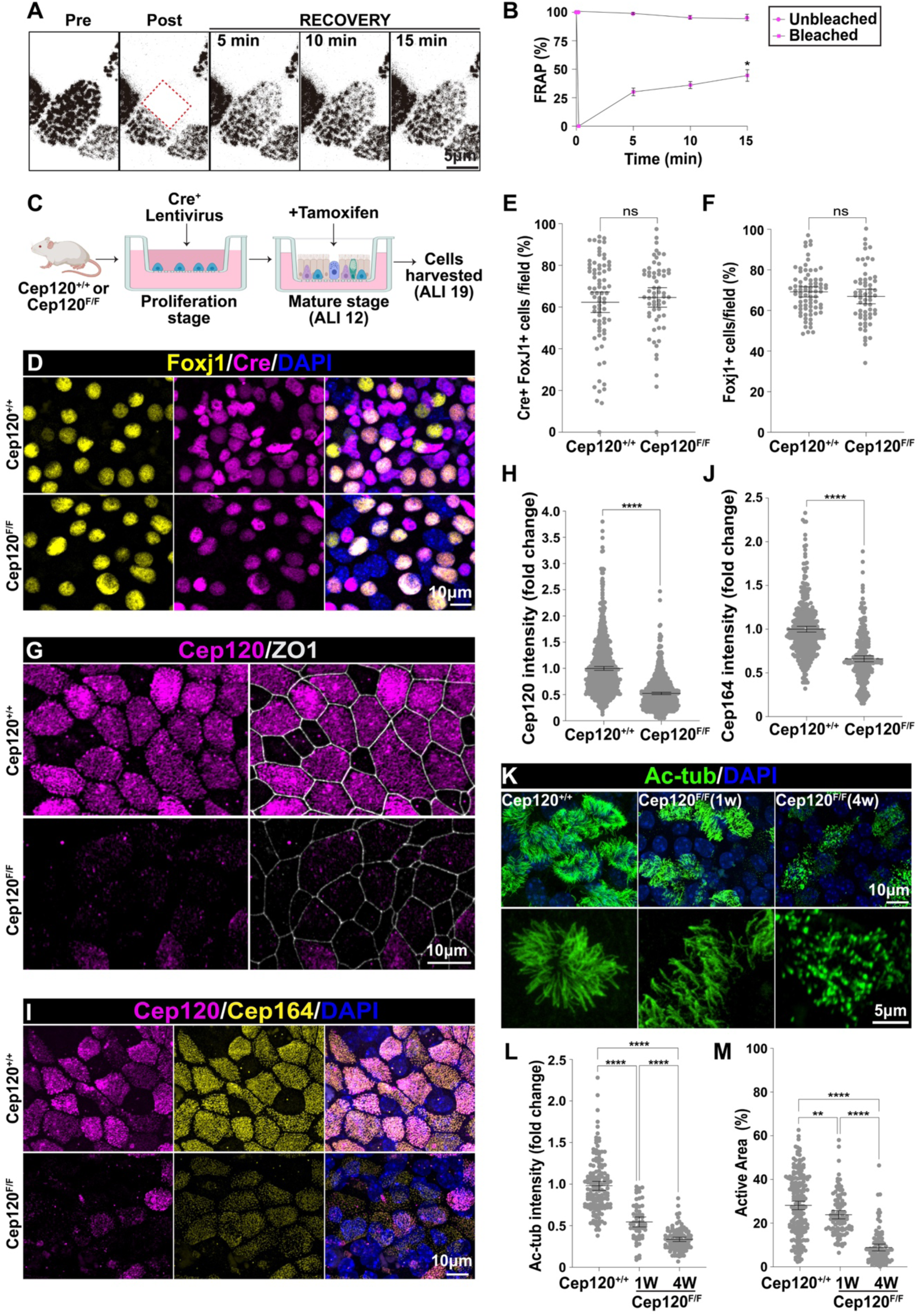
Conditional deletion of Cep120 *in vitro* disrupts basal body composition and results in loss of ciliary homeostasis. **A-B.** FRAP analysis of Cep120-mApple expressed in mature hTECS. Image represents a maximum intensity projection of the same cell before (Pre) and after photobleaching (Post, red dashed box), then subsequent recovery of Cep120-mApple at 5, 10 and 15 mins (N=11). The upper curve corresponds to the fluorescence intensity of unbleached regions (used as an acquisition control). **C.** Timeline of conditional Cep120 loss in mTEC derived from Cep120^F/F^ mice using tamoxifen-inducible Cre-expressing lentivirus. **D.** Immunofluorescence images of mature mTEC cultured from control (Cep120^+/+^) or Cep120^F/F^ mice stained for Foxj1 and Cre-recombinase. **E-F.** Quantification of Cre expression in Foxj1-positive cells at ALI 19. Control (N=4945 cells from 76 fields) and Cep120^F/F^ (N=4119 cells from 60 fields). **G.** Immunostaining of mTEC at ALI19 from control and Cep120^F/F^ mice for Cep120 and tight junctions (ZO1). **H.** Quantification of Cep120 fluorescence intensity per unit area in control (N=772 cells) and Cep120^F/F^ (N=689 cells) mTEC. **I.** Immunostaining of mTEC at ALI 19 from control and Cep120^F/F^ mice for Cep120, distal appendages (Cep164) and nuclei (DAPI). **J.** Quantification of Cep164 fluorescence intensity per cell in control (N=363 cells) and Cep120^F/F^ (N=281 cells) mTEC. **K.** Immunofluorescence images of mature mTEC isolated from Cep120^+/+^ or Cep120^F/F^ mice either 1 or 4 weeks post-tamoxifen washout. Cells were stained for Cre recombinase, cilia (acetylated tubulin) and nuclei (DAPI). **L.** Quantification of fluorescence intensity per unit area of acetylated tubulin as a measure of change in cilia length. Control (N=53 ROI for 1w and 93 ROI from 4w) and Cep120^F/F^ (N=56 ROI for 1w and 101 ROI from 4w). **M.** Quantification of active area of cilia motility in wildtype and Cep120^F/F^ mTEC. Statistical significance was determined by two-tailed Welch’s *t* test and 1-way Anova from 3 independent experiments. \*\*\*\**p*<0.0001; ns, not significant.

To conditionally delete Cep120, basal cells isolated from either wildtype or Cep120^F/F^ mice were infected with a tamoxifen-inducible Cre-expressing lentivirus and allowed to differentiate until fully mature (ALI ≥ d 12; **Fig. 3C**). To induce Cre expression, two doses of 4-hydroxytamoxifen (5 μM) were administered at ALI 12 and ALI 14, and cells were harvested one week after the first dose (ALI d 19; **Fig. 3C**). Cre expression was observed in both wildtype and Cep120^F/F^ derived mTECs (**Fig. 3D,E**), with no significant change in the proportion of Foxj1-positive cells (**Fig. 3D,F**), indicating that MCC differentiation was not impaired due to viral infection. There was a significant reduction in Cep120 protein levels in MCCs cultured from Cep120^F/F^ mice following Cre-induction, whereas levels were normal in wildtype MCC expressing Cre (**Fig. 3G,H**). This indicates that deletion of the Cep120 gene in mature MCC results in gradual loss of the protein, likely due to degradation of the existing pool of Cep120.

Next, we investigated whether conditional loss of Cep120 impacts other BB-associated substructures, specifically the distal appendages, basal feet, rootlets, as well as proteins found in the BB lumen of the MCC. There was a significant reduction in BB-associated localization of distal appendage components Cep164 and Cep83 in Cep120^F/F^ MCC after 1 week of Cep120 loss (**Fig. 3I,J; Fig. S2A, B**), suggestive of a defect in distal appendage structure or function. Quantification of basal foot components ODF2 and Centriolin, which occupy distinct spatial positions relative to the basal body wall in MCCs (Nguyen *et al*, 2020), both showed a significant reduction of apical BB-associated abundance (**Fig. S2C,D; S2E,F**). There was also a reduction in levels of Rootletin, a key component of BB rootlets essential for their organization and function (Vijayakumaran *et al*, 2026) (**Fig S2I, J**). We also immunostained for proteins found in the lumen of basal bodies, namely Centrin and Cep135 (Ohta *et al*, 2002; Wolfrum & Salisbury, 1998). There was a reduction in Centrin levels upon loss of Cep120, but no significant difference in the apical localization of Cep135 between wildtype and Cep120^F/F^ MCC (**Fig. S2G,H; S2K,L**), indicating that not all BB proteins are similarly impacted. Of note, these BB defects became more pronounced with time; after 4 weeks post-tamoxifen induction, there was a more pronounced loss of Cep120, a larger decrease in Cep164 signal compared to 1 week, including a significant loss of Cep135 evident at BB of mature MCC (**Fig. S3A-E**).

Finally, we examined the effects of Cep120 loss on the maintenance of cilia structure and motility. In cultures from Cep120^F/F^ mice the cilia of MCC were shortened or completely absent at ALI 19, whereas ciliary morphology appeared normal in wild-type controls (**Fig. 3K,L**). Ciliary motility of mature mTEC cultures derived from wildtype or Cep120^F/F^ mice measured one and four weeks after the first dose of 4-hydroxytamoxifen showed a statistically significant but modest decline compared to the control (**Fig. S3F and Supp. Videos 1 and 2**). However, we observed a significant reduction in the active area of ciliary motility in Cep120^F/F^ compared to wild type mTECs (**Fig. 3M**). Of note, the defects in cilia structure and motility also become more pronounced with time (4 weeks) in the absence of Cep120 (**Fig. 3K-M; Fig. S3F**). These results indicate that genetic depletion of Cep120 in fully differentiated MCCs is sufficient to disrupt ciliary homeostasis. Collectively, these findings demonstrate that Cep120 is required for preserving the integrity of BB substructures in mature MCC during homeostasis, and this function is essential for maintenance of ciliary structure and function of mature MCC.

### Deletion of Cep120 in mature multiciliated cells *in vivo* disrupts cilia homeostasis and causes mucous cell metaplasia

To determine the role of BB-mediated maintenance of ciliary homeostasis *in vivo*, we used an inducible mouse strain, Foxj1-Cre^ERT2^ (Muthusamy *et al*, 2014), to generate Foxj1-Cre^ERT2^;Cep120^F/F^ and littermate controls (**Fig 4A**). Since Cep120 has a short half-life and is continuously expressed in mature MCC (Mahjoub *et al*., 2010), this model also allowed rapid control of expression in the mature epithelia in aged mice. Tamoxifen chow was provided to 12-month old Foxj1-Cre^ERT2^;Cep120^F/F^ and Cep120^F/F^ mice continuously for 2 months (**Fig. 4A**) to induce Cre-mediated recombination. There was robust Cre expression in the airways of Foxj1-Cre^ERT2^;Cep120^F/F^ animals while no expression was evident in the Cep120^F/F^ mice, as expected (**Fig. 4B,C**). Importantly, induction of Cre did not significantly affect the abundance of the existing Foxj1-positive cell population (**Fig. 4C,D**), which is consistent with the slow turnover rate of these mature cells in the airway (Roberson *et al*., 2020).

**Figure 4:**
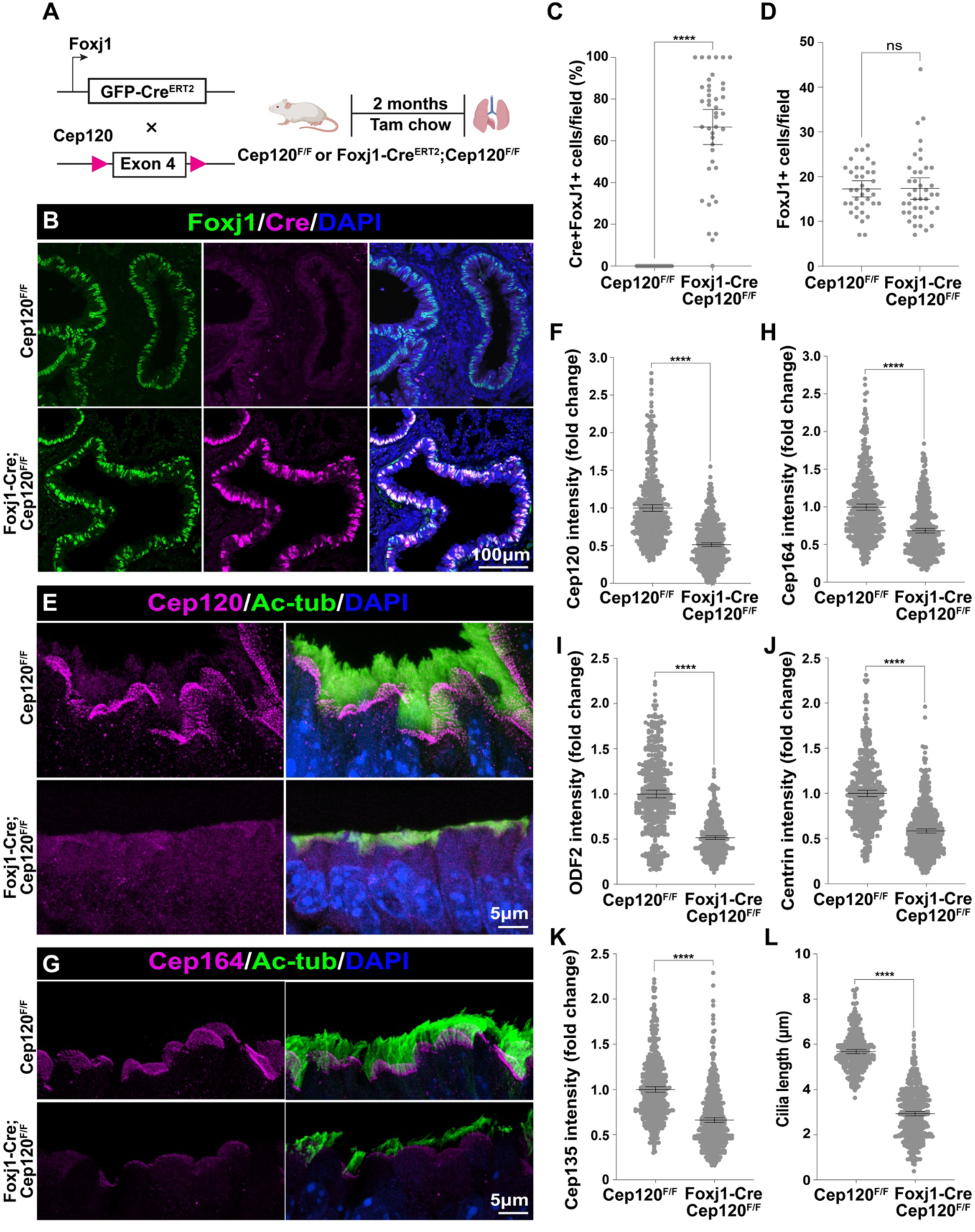
Conditional deletion of Cep120 in mature multiciliated cells *in vivo* disrupts cilia homeostasis. **A.** Timeline of conditional Cep120 deletion strategy *in vivo*. Tamoxifen chow was given to adult Foxj1-Cre^ERT2^;Cep120^F/F^ and littermate control mice for 2 months, and lung harvested for analysis. **B.** Immunofluorescence images of lung sections from Cep120^F/F^ and Foxj1-Cre^ERT2^;Cep120^F/F^ mice stained for MCC (Foxj1), Cre recombinase, and nuclei (DAPI). **C.** Quantification of the percentage of Foxj1 cells expressing Cre recombinase in lungs of Cep120^F/F^ (N=622 cells from 36 fields from 3 mice) and Foxj1-Cre^ERT2^;Cep120^F/F^ (N=711 cells from 42 fields from 3 mice). **D.** Quantification of Foxj1-positive cells per unit area in lung sections from Cep120^F/F^ (N=36 fields from 3 lungs) and Foxj1-Cre^ERT2^;Cep120^F/F^ (N=42 fields from 3 lungs) mice **E.** Immunofluorescence images of lung sections from 16 month-old Cep120^F/F^ and Foxj1-Cre^ERT2^;Cep120^F/F^ mice immunostained for Cep120, cilia (acetylated tubulin) and nuclei (DAPI). **F.** Quantification of Cep120 fluorescence intensity per unit area from Cep120^F/F^ (N= 426 cells from 4 lungs) and Foxj1-Cre^ERT2^;Cep120^F/F^ (N=481 cells from 5 lungs cells). **G.** Immunofluorescence images of lung sections from Cep120^F/F^ and Foxj1-Cre^ERT2^;Cep120^F/F^ mice stained for distal appendage protein Cep164, cilia (acetylated tubulin), and nuclei (DAPI). **H.** Quantification of Cep164 fluorescence intensity per cell from control Cep120^F/F^ (N=471 cells from 4 lungs) and Foxj1-Cre^ERT2^;Cep120^F/F^ (N=492 cells from 5 lungs) mice. **I.** Quantification of ODF2 fluorescence intensity per cell from Cep120^F/F^ (N=409 cells from 3 lungs) and Foxj1-Cre^ERT2^;Cep120^F/F^ (N=421 cells from 5 lungs) mice. **J.** Quantification of centrin fluorescence intensity per cell from Cep120^F/F^ (N=451 cells from 4 lungs) and Foxj1-Cre^ERT2^;Cep120^F/F^ (N=564 cells from 5 lungs) mice. **K.** Quantification of Cep135 fluorescence intensity per cell from Cep120^F/F^ (N=505 cells from 4 lungs) and Foxj1-Cre^ERT2^;Cep120^F/F^ (N=561 cells from 5 lungs) mice. **L.** Quantification of cilia length from Cep120^F/F^ (N=338 cells from 4 lungs) and Foxj1-Cre^ERT2^;Cep120^F/F^ (N=491 cells from 5 lungs) mice. Statistical significance was determined by two-tailed Welch’s *t* test. \*\*\*\**p*<0.0001.

Immunofluorescence staining of lung sections showed that expression of Cep120 in mature MCCs was significantly reduced in the Foxj1-Cre^ERT2^;Cep120^F/F^ mice compared with littermate controls (**Fig. 4E,F**). Consistent with the *in vitro* experiments (**Fig. 3 and Fig. S2, S3**), there was a concurrent apical loss of several BB components including Cep164 (**Fig. 4G,H**), ODF2 (**Fig. S4A,4I**), Centrin (**Fig. S4B,4J**) and Cep135 (**Fig. S3C,4K**) upon Cep120 deletion in the mature MCC, further supporting the idea that Cep120 loss leads to instability of multiple BB substructures. Cilia were sparse and shortened in length in MCC lacking Cep120 (**Fig.4E,L**), similar to the loss of cilia maintenance we observed *in vitro* (**Fig 3**).

Finally, we examined the airways of Foxj1-Cre^ERT2^;Cep120^F/F^ mice for pathologies found in COPD and asthmatic airways, namely mucous cell metaplasia, increased inflammatory signaling, and immune cell infiltration/accumulation. Both MUC5AC and the CLCA1 are downstream transcriptional targets of IL-13-mediated STAT6-dependent inflammatory signaling (Alevy *et al*, 2012; Kuperman *et al*, 2002; Tanabe *et al*, 2008). Foxj1-Cre^ERT2^;Cep120^F/F^ airways were significantly enriched for MUC5AC-positive (**Fig. 5A,B**) and CLCA1-positive cells (**Fig. 5C,D**). This indicates increased mucous cell metaplasia upon genetic disruption of basal body as is observed in patient lungs where basal bodies are mislocalized (**Fig. 1**). Moreover, there was an accumulation of immune cells, namely neutrophils and macrophages, adjacent to the small airways (**Fig. 5E-H**), indicative of peri-bronchial inflammation. Altogether, these results indicate that disruption of BB composition and function induced by Cep120 deletion in mature MCC disrupts the homeostasis of motile cilia *in vivo*, causing lung pathologies that are similar to those observed in patients with COPD and asthma.

**Figure 5:**
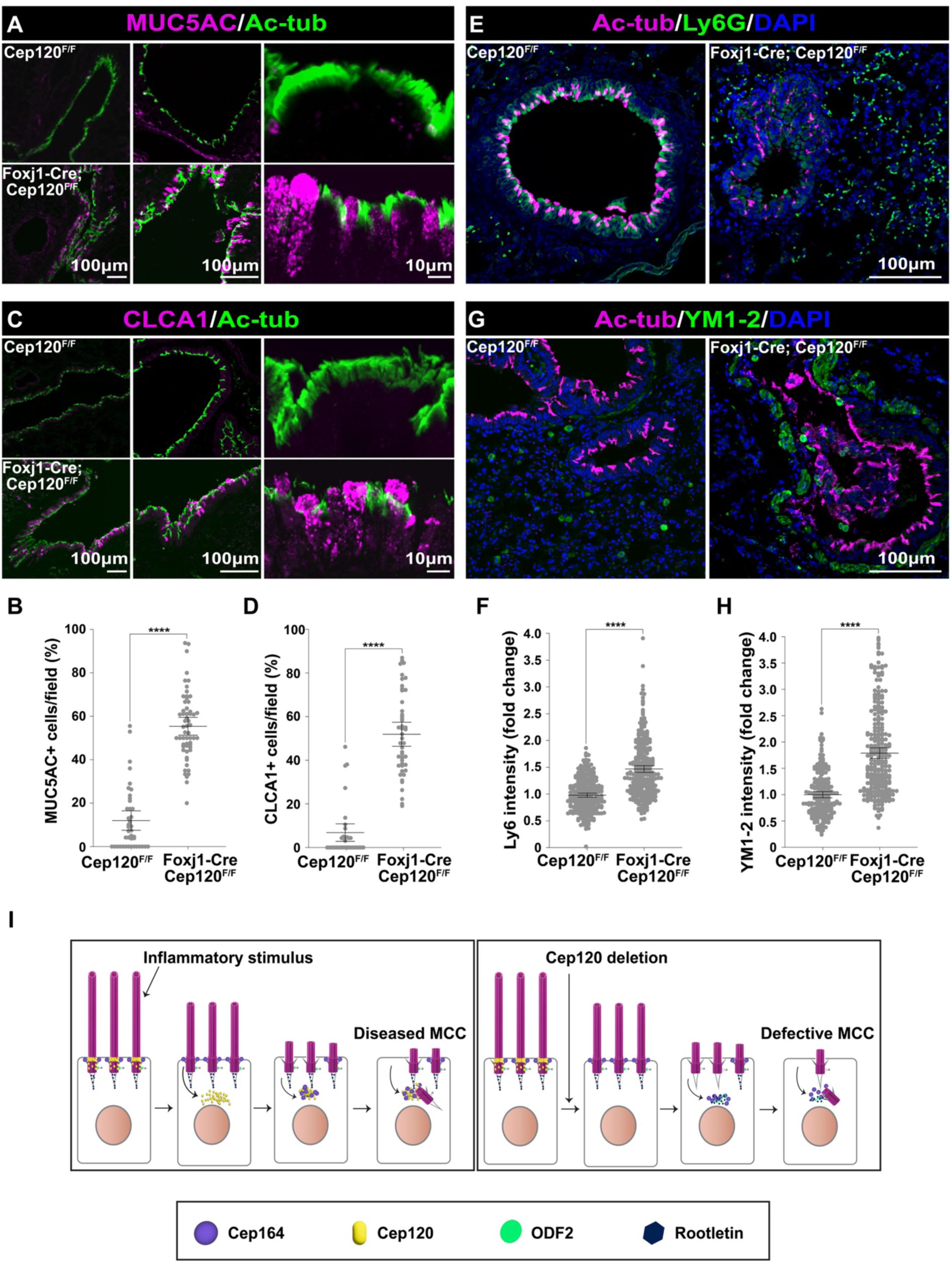
Cep120 depletion *in vivo* leads to lung inflammation and mucous cell metaplasia. **A.** Immunofluorescence staining of lung sections for secreted mucin (MUC5AC) and cilia (acetylated tubulin). **B.** Percentage of cells expressing MUC5AC in Cep120^F/F^ (N=975 cells from 42 fields from 4 lungs) and Foxj1-Cre^ERT2^;Cep120^F/F^ (N=1287 cells from 58 fields from 5 lungs) mouse lungs. C. Immunofluorescence staining of lung sections for secreted glycoprotein (CLCA1) and cilia (acetylated tubulin). **D.** Quantification of percentage of cells expressing CLCA1 in lungs of Cep120^F/F^ (N=803 cells from 36 fields from 4 lungs) and Foxj1-Cre^ERT2^;Cep120^F/F^ (N=1039 cells from 47 fields from 5 lungs) mice. E. Immunofluorescence images of lung sections for cilia (acetylated tubulin), neutrophils (Ly6G) and nuclei (DAPI). **F.** Quantification of fluorescence intensity per unit area of Ly6G from lungs of Cep120^F/F^ (N= 264 ROI from 40 fields from 4 lungs) and Foxj1-Cre^ERT2^;Cep120^F/F^ (N=275 ROI from 47 fields from 5 lungs) mice. **G.** Immunofluorescence images of lung sections for cilia (acetylated tubulin), M2 macrophages (YM1-2) and nuclei (DAPI). **F.** Quantification of fluorescence intensity per unit area of YM1-2 from lungs of Cep120^F/F^ (N= 209 ROI from 38 fields from 4 lungs) and Foxj1-Cre^ERT2^;Cep120^F/F^ (N=257 ROI from 40 fields from 5 lungs) mice. **I.** Model of stepwise loss of basal body proteins and cilia homeostasis in acquired airway diseases, or upon genetic disruption of basal body function in mature multiciliated cells. Statistical significance was determined by two-tailed Welch’s *t* test. \*\*\*\**p*<0.0001.

## Discussion

In this study, we identify BB disruption as a feature of acquired airway ciliopathies and provide evidence that BB integrity is required to maintain cilia function in mature MCC (**Fig. 5I**). In human diseased tissues, several BB proteins were displaced from their apical locations, while TEM revealed BB dissociation from the apical surface. Similar changes were observed following IL-13 or H₂O₂ exposure *in vitro*, as well as in *Alternaria* challenge in mice *in vivo*. These observations were supported mechanistically by Cep120 depletion. Together, our findings support a model in which the function of the BB is not simply a developmental template for cilia but also extends to preserving the organization and functions of motile cilia after MCC differentiation is complete.

A central implication of our findings is that BB dysfunction can contribute to cilia loss by compromising the structures that anchor and support the axoneme. Distal appendage proteins support BB docking, basal-foot proteins and rootlets help organize and orient BBs, while other BB-associated complexes provide structural and trafficking functions. Disruption of these components could weaken BB anchoring, alter ciliary orientation, or impair the delivery, retention, and turnover of proteins needed by the axoneme. The loss of multiple BB-associated markers together with cilia shortening or absence upon loss of Cep120 (**Fig. 3,4,S2,S3,S4**) are consistent with this theory. In human disease tissues, the presence of cytoplasmic BB and shortened cilia further links BB disorganization with compromised ciliary structure, although those samples cannot establish which event occurred first. However, the *in vitro* assays point to a stepwise change in BB protein composition; Cep120 aggregates were observed in some disease-associated MCCs in which Cep164 or Cep83 had not yet visibly left the apical region (**Fig. 1H,2G**), suggesting that Cep120 mislocalization may precede more extensive BB disruption.

Our results also demonstrate that parts of the BB-cilia assembly machinery remain active in mature MCCs for homeostasis. Airway MCCs have long lifespans, and cilia must remain functional despite ongoing protein turnover and exposure to airway stressors. Cep120 persists in mature airway MCCs, and its conditional removal from already differentiated cells is sufficient to disrupt BB-associated structures and cilia. This argues that at least some BB components are continuously required after development, in addition to initial BB production and cilia assembly. Mature cells may therefore maintain cilia through ongoing local renewal, protein trafficking, and repair processes that reuse or adapt components of the assembly pathway.

The insults examined here represent distinct but relevant features of airway disease. IL-13 is associated with T2 airway inflammation and mucous cell metaplasia, whereas H₂O₂ provides an acute oxidative challenge (Gray *et al*., 2004; Kikuchi *et al*., 2004; Kobayashi *et al*., 1992; Price & Sisson, 2019). Both reduced ciliary length and altered BB-protein organization in mature MCC. The *Alternaria* model adds an *in vivo* T2 inflammatory context in which mucous cell metaplasia, cilia shortening, and loss of apical Cep120 appear to occur together. Other disease-relevant exposures could also converge on BB dysfunction through different mechanisms. Cigarette smoke and other oxidants are known to impair ciliary function and engage autophagy-associated protein degradation (Cloonan *et al*., 2014; Lam *et al*., 2013). IL-13 exposure was shown to result in decreased Foxj1 expression, providing another plausible mechanism for loss of cilia in MCC (Gomperts *et al*, 2007). However, those studies did not distinguish between Foxj1 levels in mature MCC versus cells undergoing differentiation. Oxidative signaling may also alter protein stability, cytoskeletal organization, or protein trafficking (Duong *et al*, 2024; Holmström & Finkel, 2014). In COPD, chronic smoke exposure, inflammation, mucus obstruction, and repeated epithelial injury coexist, while asthma involves cytokines and remodeling that may alter MCC morphology and function. These conditions could therefore affect BB and cilia homeostasis both directly—through oxidative damage or altered protein handling—and indirectly, by changing transcription of BB and ciliary genes, trafficking of these factors to BB, or apical cytoskeleton disorganization.

The broader importance of BB in cilia maintenance in MCC is highlighted by studies on primary cilia and other BB-dependent processes. In primary ciliated cells, defects in Cep120 and distal appendage proteins can impair ciliogenesis, BB maturation, or cilium-associated functions (Betleja *et al*., 2018; Je & Ko, 2024; Joseph *et al*., 2018; Tsai *et al*, 2019). BB proteins also participate in trafficking and signaling beyond the cilium itself (Fernandes-Mariano *et al*, 2025). Such findings make it plausible that acquired injury to BB structure/composition could affect cilia homeostasis in multiple tissues, not only airway motile cilia. Our study extends this general concept by showing that perturbing Cep120 in mature airway MCCs affects cilia maintenance. Whether similar mechanisms operate in other motile-ciliated epithelia, such as ependymal or reproductive tissue MCC, remains to be tested.

Several limitations define the next steps. First, the fate of BB and cilia components displaced from their normal locations is unclear. Cytoplasmic aggregates could represent sequestered proteins, stalled assembly or trafficking intermediates, material targeted for degradation, or some combination of the above. The removal of the pathologic stimulus does not resolve these BB defects (**Fig. 2G**), indicating that restoration of BB and cilia function will require modulation of downstream pathways. Moreover, we do not know how IL-13 or H₂O₂ causes BB proteins to change their abundance or localization, and several nonexclusive mechanisms can be involved. IL-13 affects BB and cilia through changes in gene expression or protein localization. In differentiated airway epithelium, prior work found that IL-13 reduces Foxj1 expression through STAT6-associated regulation and links this reduction to loss of apical ezrin, BB mislocalization, and subsequent loss of ciliary structures (Gomperts *et al*., 2007). This provides a plausible mechanism by which a cytokine can destabilize BB anchoring. IL-13 also promotes mucous cell proliferation and can alter the identity or state of airway MCC (Zhu *et al*, 1999). In the present study, some cells with Cep120 aggregates also expressed MUC5AC, consistent with an abnormal or transitional cell state (**Fig. 2H**).

Despite these unknowns, our findings support a model in which mature MCCs require ongoing BB integrity to sustain cilia, and inflammatory or oxidative airway environments disrupt this maintenance system. Defining the sequence from stimulus to BB remodeling to cilia loss may reveal intervention points for preserving mucociliary function in acquired airway diseases.

## Methods

### Ethics statement for human studies

Tissues were isolated from lungs surgically removed during lung transplantation donated for research, as previously described (Byers *et al*, 2013; Horani *et al*, 2018). Cells were also isolated from tissues of deceased individuals and exempted as human research (human tracheobronchial epithelial cells). Lung tissues were fixed in 10% neutral buffered formalin before paraffin embedding and sectioning for histopathology analysis.

### Mouse models

All animal studies were performed in accordance with the guidelines of the Institutional Animal Care and Use at Washington University in St. Louis (protocol #24-0259) and the National Institutes of Health. Crosses between Cep120^F/F^ (Wu *et al*., 2014) and the Foxj1-Cre^ERT2^ (Jackson Labs, 027012) (Muthusamy *et al*., 2014) transgenic strain were used to generate Tamoxifen-inducible Foxj1-Cre^ERT2^;Cep120^F/F^ animals and littermate controls. To induce Cep120 deletion in adult mice, Tamoxifen chow (Tamoxifen citrate 400 mg/kg, Inotiv, TD.130860) was administered for 60 days prior to lung collection. For the *Alternaria* mouse model, *Alternaria alternata* extract (Greer Laboratories, NC1620293) was reconstituted at 1 mg/mL solution in sterile saline. Five months-old C57Bl/6 mice were treated i.n. with either 25 μg *Alternaria* extract (in 25 μL) or with PBS only (25 μL) under isoflurane anesthesia every 48 hours for a total of 5 doses over 10 days. Lung tissue was harvested 24 hours after the last dose and processed for histopathology.

### Airway epithelial cell cultures

Primary human tracheobronchial epithelial cells (hTECs) were cultured as previously described (Horani *et al*, 2013; Horani *et al*., 2018). Briefly, tracheobronchial airways were dissected and enzymatically digested with 1.5 mg/mL pronase (Sigma-Aldrich, 9036-06-0) for 48–72 h. Recovered basal cells were expanded on culture dishes until they reached 70-80% confluence. Cells were subsequently detached using trypsin-EDTA and seeded onto collagen-coated 12-mm Transwell Clear inserts (Corning Life Sciences, 3460) at a density of 0.3 x 10^5^ cells per insert. Mouse tracheal epithelial cells (mTECs) were isolated from tracheas obtained from wildtype, Cep120^F/F^ or Foxj1-Cre^ERT2^;Cep120^F/F^ mice as previously described (Nanjundappa *et al*., 2019; You & Brody, 2012; You *et al*, 2002). After enzymatic digestion of tracheal tissues with Pronase, basal cells were isolated and seeded on 12-mm Transwell inserts at a density of 0.5 x 10^5^ cells/insert. Upon reaching confluence, the apical medium was removed to establish an air–liquid interface (ALI) and medium in the basolateral compartment was replaced every 2 days. In some experiments, gamma-secretase inhibitor, DAPT (10 µM, Sigma, D4942), was added to medium during early differentiation (ALI day 1-4) to increase the number of MCC.

### IL-13 and H_2_O_2_ treatment

Cell treatments were added to media in the Transwell basal compartments. Mature hTECs (>ALI d 28) were incubated with medium containing 50 ng/mL human recombinant IL-13 (Peprotech, 200-13A) for 7 days, or 1 mM H_2_O_2_ (Sigma, H1009-5ML) for 18 hours. Media was replaced every 2 days. Cell preparations derived from tracheobronchial tissues from a minimum of 3 different donated lungs were used for each experiment unless indicated.

### Lentivirus infection of mTEC

Vector p-EF1a-Cre^ERT2^-3Xflag-T2A-eBFP2 with inducible expression of Cre recombinase was a gift from Bradley Bernstein (Addgene plasmid #170186; http://n2T.net/addgene:170186; RRID: Addgene_170186; (Kim *et al*, 2020)) and used to generate lentivirus by the Hope Center Viral Vectors Cores at Washington University in St. Louis. Basal cells isolated from wildtype or Cep120^F/F^ mice were infected with lentivirus at MOI of 15-20 and seeded on 24-well Transwell inserts. Once cultures were fully mature (ALI 12), (*Z*)-4-Hydroxytamoxifen (5 µM, Tocris, #3412) was added to the media in the basolateral chamber twice (at ALI 14 and ALI 16). The cells were then maintained in normal media for 1 or 4 weeks before further processing.

### Immunostaining of cultured tracheal epithelial cells

Transwell inserts of tracheal epithelial cells from human or mouse were washed three times with PBS and fixed with either 4% PFA for 10 mins at room temperature, or 100% ice-cold methanol at −20 °C for 15 mins, depending on the antigen. Fixed cells were permeabilized in PBS-T (either 0.2% TritonX-100 or 0.1% Tween20 in PBS) for 30 min at room temperature. Transwell filters were excised from their plastic supports and cut into 4 or 8 pieces to provide multiple equivalent samples for parallel staining. Samples were incubated with primary antibodies at 4 °C overnight, followed by Alexa Fluor-conjugated secondary antibodies (Invitrogen) for 1 hour at room temperature. Full details of antibodies and dilutions used are provided in Table S1. Following secondary antibody staining, cells were washed three times with PBS, nuclei stained with DAPI and mounted in either in Mowiol antifade mounting medium containing N-propyl gallate (Sigma-Aldrich) or Fluoroshield containing DAPI (Sigma-Aldrich).

### Immunostaining of human and mouse lung tissue

Isolated trachea and lungs from Foxj1-Cre^ERT2^;Cep120^F/F^ mice and littermate controls were fixed with 4% PFA in PBS for 24 hours at 4°C and then processed for embedding in paraffin. 10 µm tissue sections were collected on Superfrost slides (Thermofisher Scientific). Human lung specimens were cut into 5 µm sections. Sections on slides were incubated in antigen retrieval buffer (sodium citrate, pH 6) for 30 mins in a boiling water bath, then allowed to cool to room temperature. Samples were permeabilized with PBS-T for 10 mins at room temperature, incubated in blocking buffer (3% BSA in PBS-T) for 1 hour, then with primary antibodies (Table S1) overnight at 4 °C, followed by secondary antibodies (Table S1) for 1-2 hours at room temperature. Nuclei were counterstained with DAPI, and samples were mounted in Mowiol. For human lung sections, paraffin embedded formalin fixed tissues on glass slides were rehydrated and subjected to antigen retrieval as previously described (Brody *et al*, 2025). Tissues were incubated in antibody blocking solution containing 2% fish gelatin (Sigma Aldrich #7765), 5% donkey serum (Sigma-Aldrich, #9663), and 0.1% TritonX100 in PBS for an hour prior to processing using the same protocol as described for cells on membranes.

### Microscopy and image analyses

Images of immunostained mouse tracheal epithelial cell cultures or lung sections were captured using a Nikon Eclipse Ti-E inverted spinning disk confocal microscope equipped with 10x Plan Fluor (0.30 N.A.), 20x Plan Apo air (0.75 N.A.), 40x Plan Fluor oil immersion (1.30 N.A.), 60x Plan Fluor oil immersion (1.4 N.A.) or 100x Plan Fluor oil immersion (1.45 N.A.) objectives (Nikon). Digital optical sections (z-stacks) at 0.2-0.3 μm intervals were captured using a Hamamatsu ORCA-Fusion Digital CMOS camera at room temperature, and three-dimensional image reconstructions were produced. Images were processed and analyzed using Elements AR 5.21 (Nikon) and Fiji softwares. Images of human lung sections were acquired using a 63X (1.30 N.A.) Leica HCX Plan S-APO oil lens on a Leica 6000 microscope equipped with a cooled digital camera (DFC7000T, Leica) interfaced with imaging software (LAS X, Leica). Images were globally adjusted for brightness and contrast using Fiji.

For quantification of the relative fluorescent intensity of basal body-associated proteins in cultured tracheal epithelial cells, the relative intensity per unit area was calculated. The surface area was first determined for each cell by using apical cell-cell junctions to outline each cell. The total signal intensity of the BB protein in each cell was measured and divided by the surface area of the cell to obtain the relative fluorescence intensity per unit area values. At least 10 different fields from each filter were acquired and analyzed for each sample. For analyses of basal body proteins in mouse lung sections, a constant Region of Interest (ROI, a 41.63 µm^2^ area of measurement) was applied to individual cells stained with the respective basal body markers. At least 10 different fields encompassing the large and small airways were acquired and analyzed for each sample. The fluorescence intensity per unit area values were normalized to the mean of the control to obtain the fold change of fluorescence signal for each experiment. For basal body localization in human lung specimens, at least 5 fields from each lung sample were scored for the apical position of Cep120 by immunofluorescence. For abundance of Cre-expression in MCC post-tamoxifen addition, the total number of dual Cre-positive and Foxj1-positive cells per field were quantified. For abundance of MUC5AC in mouse airways, the total number of MUC5AC-positive cells per field was determined. For cilia length measurements in mTEC and hTEC cultures, the total fluorescence intensities per field was used as a proxy for cilia length. In lung tissues, cilia length was determined by measuring them beginning from the co-stained basal bodies until the ciliary tips. All values were obtained from 3 independent experiments of cultured tracheal epithelial cells.

### Analysis of cilia motility

Cilia beat frequency was measured from cells on Transwell membranes using a Nikon Ti inverted microscope enclosed in a temperature-controlled environmental chamber held at 37 °C, using phase contrast and Hoffman modulation contrast lenses 20X (Plan Fluoro, Nikon) or 40X (NAMC3, Nikon) as described (Brody *et al*., 2025). Images were recorded over 2-3 seconds from at least 5 fields of each Transwell insert (24-well) using a high-speed video CMOS camera and processed using Sisson-Ammons Video Analysis (SAVA) software (Ammons Engineering, Mt. Morris, MI, USA) according to established methodologies (Sisson *et al*, 2003). Quantification was performed on three independent experiments. To visualize cilia using live-cell imaging, samples were incubated with 1 mM SiR-Tubulin (Spirochorme) for 1 h at room temperature. Samples were washed using culture medium then imaged using iALI.

### Ultrastructure Expansion microscopy (U-ExM)

Expansion microscopy was performed as previously described with slight modifications (Gambarotto *et al*., 2019; Langner *et al*., 2024). Cultures of mature hTEC (>ALI 28) on 12-well inserts were washed twice with PBS and fixed with 4% PFA in PBS for 10 mins. Cells were incubated with 1 mL anchoring solution containing 1.4% formaldehyde (Sigma-Aldrich, F8775) and 2% acrylamide (A4058, Sigma-Aldrich) in PBS for 3 hours at 37°C. The inserts were then transferred to a cold room at 4 °C for the subsequent gelation steps. For each Transwell filter 90 μL of monomer solution (MS) composed of 50 μL sodium acrylate (stock solution of 38% (w/w) diluted in water, 408220, Sigma-Aldrich), 25 μL acrylamide (40% stock solution, A4058, Sigma-Aldrich), 5 μL of N, N′-methylenbisacrylamide (BIS, 2%, M1533, Sigma-Aldrich), and 10 μL of 10x PBS was prepared. The anchoring solution was removed from the filters one at a time, then the 90 μL of MS was quickly mixed with ammonium persulfate (APS, 17874, Thermo Fisher Scientific) and tetramethylethylenediamine (TEMED, 17919, Thermo Fisher Scientific) at a final concentration of 0.5% each and added to each filter. A 10 mm coverslip was placed on top of the MS gently and incubated for 15 mins in the cold room. The inserts were placed in a humidity chamber and incubated at 37°C for 1 hour. After polymerization, the solidified filter-gel-coverslip sandwich was gently cut out from the plastic insert using a scalpel and placed in 10 mL denaturation buffer (200 mM SDS, 200 mM NaCl, 50 mM Tris H_2_O, pH 9) in a 50 ml Falcon tube. The tube was placed in boiling water for 1 hour then cooled to room temperature for 30 mins. The gel was transferred to a 10 cm plastic dish and expanded in ddH_2_O for 15 mins three times. For lung specimens (normal, COPD and asthma), 10 μm sections were collected on slides and expanded using our published methods (Langner *et al*., 2024).

For immunostaining, a 12 mm biopsy punch was used to excise a piece from the expanded gel, which was then washed three times with PBS for 15 mins each to shrink the gel. The gel was transferred to a 2 mL Eppendorf tube and incubated in 100 μL of primary antibodies (Table S1) diluted in PBS with 3% BSA and 0.1% TritonX-100 overnight at 4 °C. Following 3 washes with PBS-T, the gel was incubated with secondary antibodies overnight at 4°C. The gel was washed 3-4 times with double distilled H_2_O for final expansion and incubated overnight in 0.2% propyl gallate in ddH_2_O. For microscopy, the gel was placed in a glass-bottom imaging dish and imaged on a Nikon N-Sparc AX/AX R confocal microscope using a 60x Plan Apo oil immersion (1.4 N.A.) objective. Image analysis was performed using Nikon Elements using default deconvolution parameters and Fiji software.

### Transmission electron microscopy

Human lung samples were fixed in 2% paraformaldehyde and 2.5% glutaraldehyde (Sigma-Aldrich) in 100 mM phosphate buffer (pH 7.2) for 24 hours at room temperature. Samples were subsequently post-fixed for 1 hour in 1% osmium tetroxide, followed by staining with 1% aqueous uranyl acetate (Ted Pella, Inc.) for 1 hour. Tissues were dehydrated through a graded series of alcohol and embedded in Eponate 12 resin (Ted Pella, Inc.). Ultrathin sections (90 nm) were post-stained with uranyl acetate and lead citrate, placed on grids, and imaged using a JEOL 1200 EX transmission electron microscope (JEOL USA, Peabody, MA, USA), and an 8-megapixel digital camera (Advanced Microscopy Techniques, Woburn, MA, USA).

### Fluorescence recovery after photobleaching (FRAP)

Normal human basal cells were transduced at 10 MOI with a lentivirus expressing Cep120-mApple (Vectorbuilder, pLVX-Puro-EF1A-Cep120-V5-mApple) and resuspended in hTEC complete medium at a density of 100,000 cells/100 µL. Cells were then cultured on the bottom of the Transwell filter at ALI in an inverted orientation (iALI). Briefly, a 24-well size Transwell filter was placed upside-down in the middle of a well in a 6-well cell culture dish filled with 2 mL of hTEC complete medium. A 100µL aliquot (containing 100,000 cells total) was added to the apical surface of the Transwell filter, the droplet held in place using the lid of the 6-well plate, then incubated for 48 hours to allow cell attachment. After two days, the Transwell was turned right side up and placed in a well of a 24-well cell culture dish. 250 µL of medium was added to the cell-free apical compartment, and 750 µL added to the basal compartment. The medium was exchanged every two days and incubated until cells reached confluence. To induce iALI, cells were incubated in serum-free hTEC medium only in the top chamber instead of basal compartment.

Mature hTEC cultures at iALI >22 were used for FRAP experiments using the following settings: a 50 µm-thick PET membrane pre-cut with a 6 mm aperture in its center was laid on the bottom glass of an imaging dish (Cellvis P06-1.5H-N). That setting provided a platform for the insert while preserving imaging capabilities without damaging the cells. Inserts were centered on the aperture on the PET membrane and the well filled with hTEC-SF medium. Photobleaching experiments were performed using a Nikon AXR laser scanning confocal microscope equipped with 8K Galvo scanner and Tokai-hit stage top incubator for temperature, humidity and CO2 regulation, and equipped with a FRAP module. A 5 x 5 µm rectangular ROI was used to photobleach a portion of the basal bodies in a given cell using a 561 nm laser set at 50% power with stimulation for 5 seconds. A total z-stack of 3 µm with 0.3 µm step size was acquired using 2% laser power for pre-and post-bleaching timepoints. Images post-FRAP were acquired at 5 min intervals for 15 minutes total. Relative fluorescence intensity after bleaching was quantified using Nikon Elements software.

### Statistics Methods

All quantitative analyses were performed using GraphPad Prism (v11). Statistical analysis of fluorescence intensity, ciliary length and motility, were performed using 2-tailed Welch’s *t* test for comparisons between 2 groups, and 1-way ANOVA for comparisons between more than 2 groups. For all experiments, data are displayed as dot plots with mean at 95% confidence interval.

## Supporting information

Supplementary Video 1 - Control

Supplementary Video 2 - Cep120 depletion

## Acknowledgments

We would like to thank Dr. Wandy Beatty at the Molecular Microbiology Imaging Facility (Washington University in St Louis) for help with transmission electron microscopy. We also thank members of the Nephrology Division for generously sharing reagents. We thank members of the Washington University Ciliopathy Research Group for helpful advice and feedback on this project, as well as critical reading of the manuscript. Some schematic figure panels were created using BioRender.com. We acknowledge the Washington University Center for Cellular Imaging (WUCCI) for providing training and assistance with image acquisition, supported in part by the Washington University School of Medicine, the Children’s Discovery Institute and St. Louis Children’s Hospital (CDI-CORE-2015-505 and CDI-CORE-2019-813), and the Foundation for Barnes-Jewish Hospital (3770 and 4642). This study was supported by funding from the National Heart, Lung and Blood Institutes (R01-HL177201) to SLB and MRM.

---

**Supplementary Video 1:** Live-cell imaging of mature mTEC derived from control (Cep120^+/+^) mice at 4 weeks post-Cre induction. Cilia were labeled with SiR-Tubulin and cells imaged using iALI at 30 frames per second for a total duration of 10 seconds.

**Supplementary Video 2:** Live-cell imaging of mature mTEC derived from Cep120^F/F^ mice at 4 weeks post-Cre induction. Cilia were labeled with SiR-Tubulin and cells imaged using iALI at 30 frames per second for a total duration of 10 seconds.

**Figure S1:**
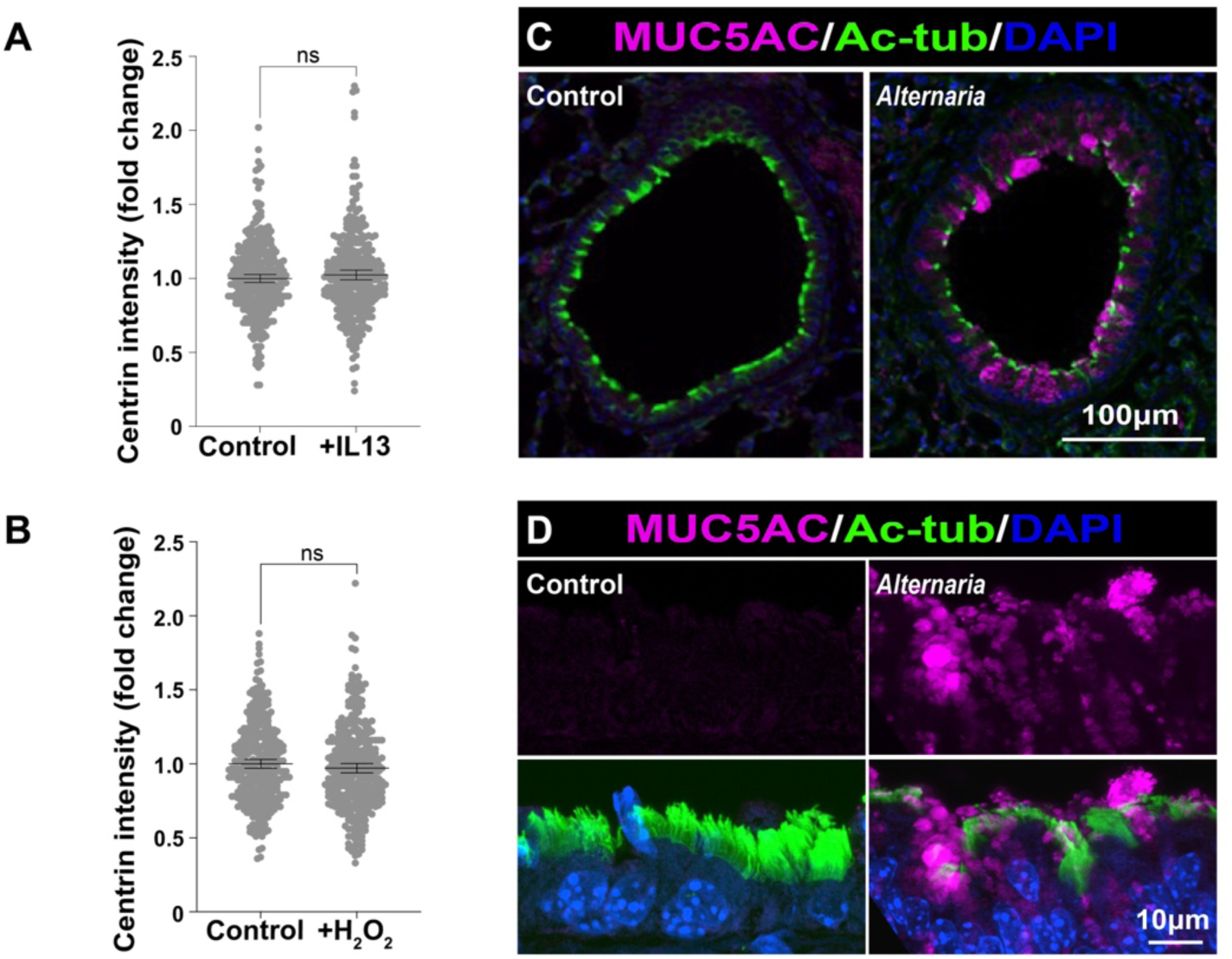
Effect of IL13-mediated inflammation on BB protein centrin *in vitro* and mucous cell metaplasia in *Alternaria*-treated mice. A-B. Quantification of Centrin fluorescence intensity per cell in hTEC treated either with IL-13 (N=313 cells) or H_2_O_2_ (N=338 cells) as well as control untreated (N=352 cells and N=337 cells, respectively) from main Fig. 2C. **C-D.** Immunofluorescence images of lung sections from wildtype mice following five intranasal doses of *Alternaria alternata* spores for 10 days. Lung sections were immunostained for MUC5AC, cilia (acetylated tubulin), and nuclei (DAPI). Statistical significance was determined by two-tailed Welch’s *t* test. ns, not significant.

**Figure S2:**
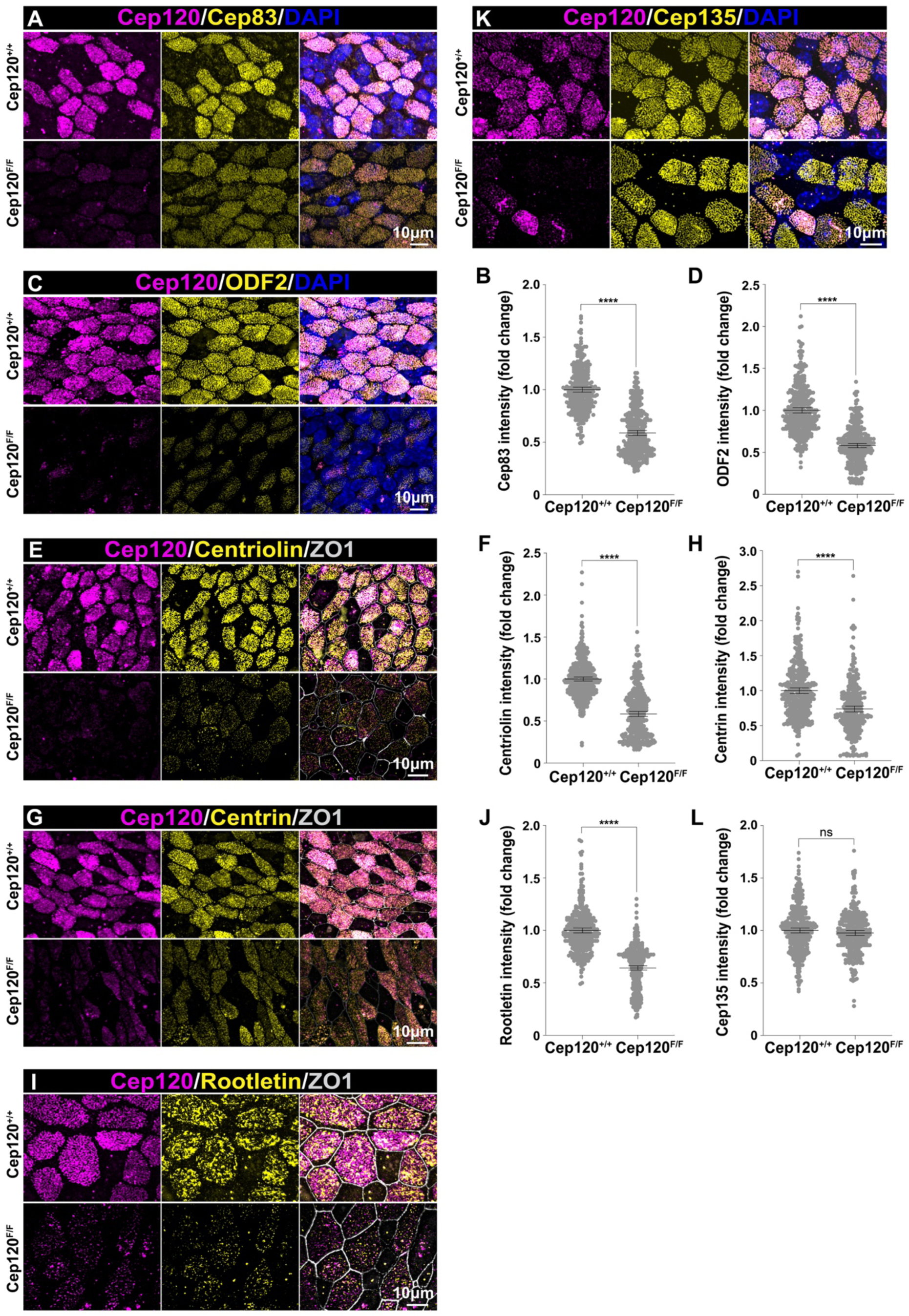
Conditional deletion of Cep120 in mature MCC *in vitro* destabilizes apical localization of other basal body-associated structures. Cre-Lentivirus infected mTEC from wildtype or Cep120^F/F^ mice harvested 7 days after tamoxifen addition, as shown in Fig 3A. **A.** Immunofluorescence staining for distal appendage component Cep83, basal bodies (Cep120) and nuclei (DAPI). **B.** Quantification of Cep83 fluorescence intensity in mature mTEC from wildtype (N=319 cells) and Cep120^F/F^ (N=329 cells) mice. **C.** Immunofluorescence staining of basal foot marker ODF2, basal bodies (Cep120), and nuclei (DAPI). **D.** Quantification of ODF2 fluorescence intensity per cell from wildtype (N=333 cells) and Cep120^F/F^ (N=338 cells) mice. **E.** Immunofluorescence staining for another basal foot protein Centriolin, basal bodies (Cep120) and cell junctions (ZO1). **F.** Quantification of Centriolin fluorescence intensity per cell in wildtype (N=384 cells) and Cep120^F/F^ (N=360 cells) mTEC. **G.** Immunofluorescence images of centriole lumen-associated Centrin, basal bodies (Cep120) and cell junctions (ZO1). **H.** Quantification of fluorescence intensity of Centrin from wildtype (N=349 cells) and Cep120^F/F^ (N=322 cells) mTEC. **I.** Immunofluorescence images of basal body rootlets (Rootletin), basal bodies (Cep120) and cell junctions (ZO1). **J.** Quantification of Rootletin fluorescence intensity per cell from wildtype (N=329 cells) and Cep120^F/F^ (N=389 cells) mTEC. **K.** Immunofluorescence images of proximal-distal lumen-associated basal body protein Cep135, basal bodies (Cep120) and nuclei (DAPI). **L.** Quantification of Cep135 fluorescent intensity per cell from wildtype (N=354 cells) and Cep120^F/F^ (N=303 cells) mTEC. Statistical significance was determined by two-tailed Welch’s *t* test from 3 independent experiments. \*\*\*\**p*<0.0001; ns, not significant.

**Figure S3:**
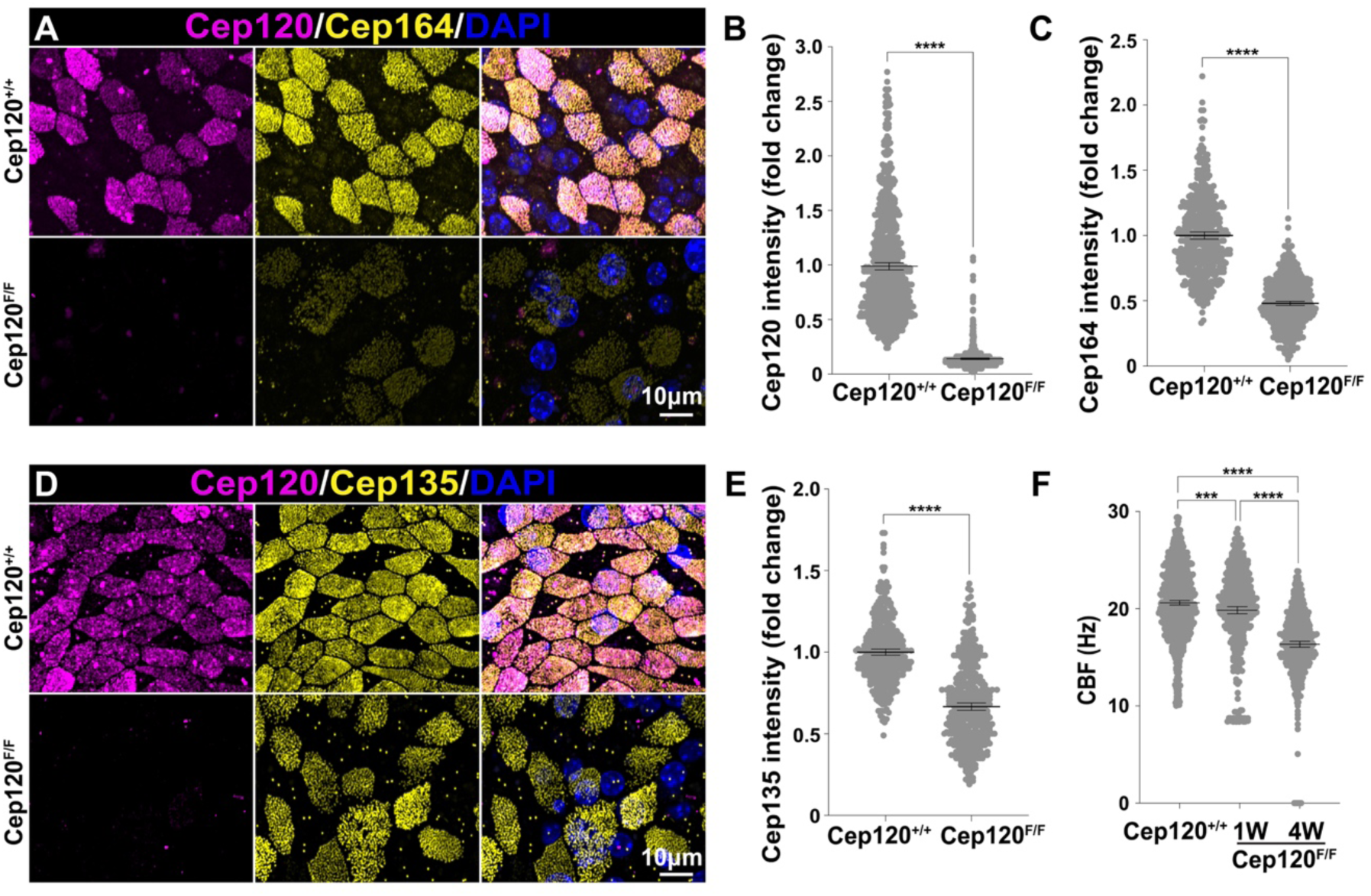
Prolonged depletion of Cep120 in mTEC increases the severity of basal body associated defects and loss of cilia homeostasis. Cre-Lentivirus infected mTEC derived from wildtype or Cep120^F/F^ mice harvested 4 weeks after tamoxifen addition. **A.** Immunostaining of mTEC cultured from wildtype and Cep120^F/F^ mice for Cep120, distal appendages (Cep164) and nuclei (DAPI). **B.** Quantification of Cep120 fluorescence intensity per cell in wildtype (N=858 cells) and Cep120^F/F^ (N=821 cells) mTEC. **C.** Quantification of Cep164 fluorescence intensity per cell in wildtype (N=487 cells) and Cep120^F/F^ (N=512 cells) mTEC. **D**. Immunofluorescence images of Cep135, basal bodies (Cep120) and nuclei (DAPI). **E.** Quantification of Cep135 fluorescent intensity per cell from wildtype (N=443 cells) and Cep120^F/F^ (N=457 cells) mTEC. **F.** Quantification of cilia beat frequency (CBF) from wildtype and Cep120^F/F^ mTEC at 1 week and 4 weeks post tamoxifen washout. Statistical significance was determined by two-tailed Welch’s *t* test and 1-way Anova from 3 independent experiments. \*\*\*\**p*<0.0001

**Figure S4:**
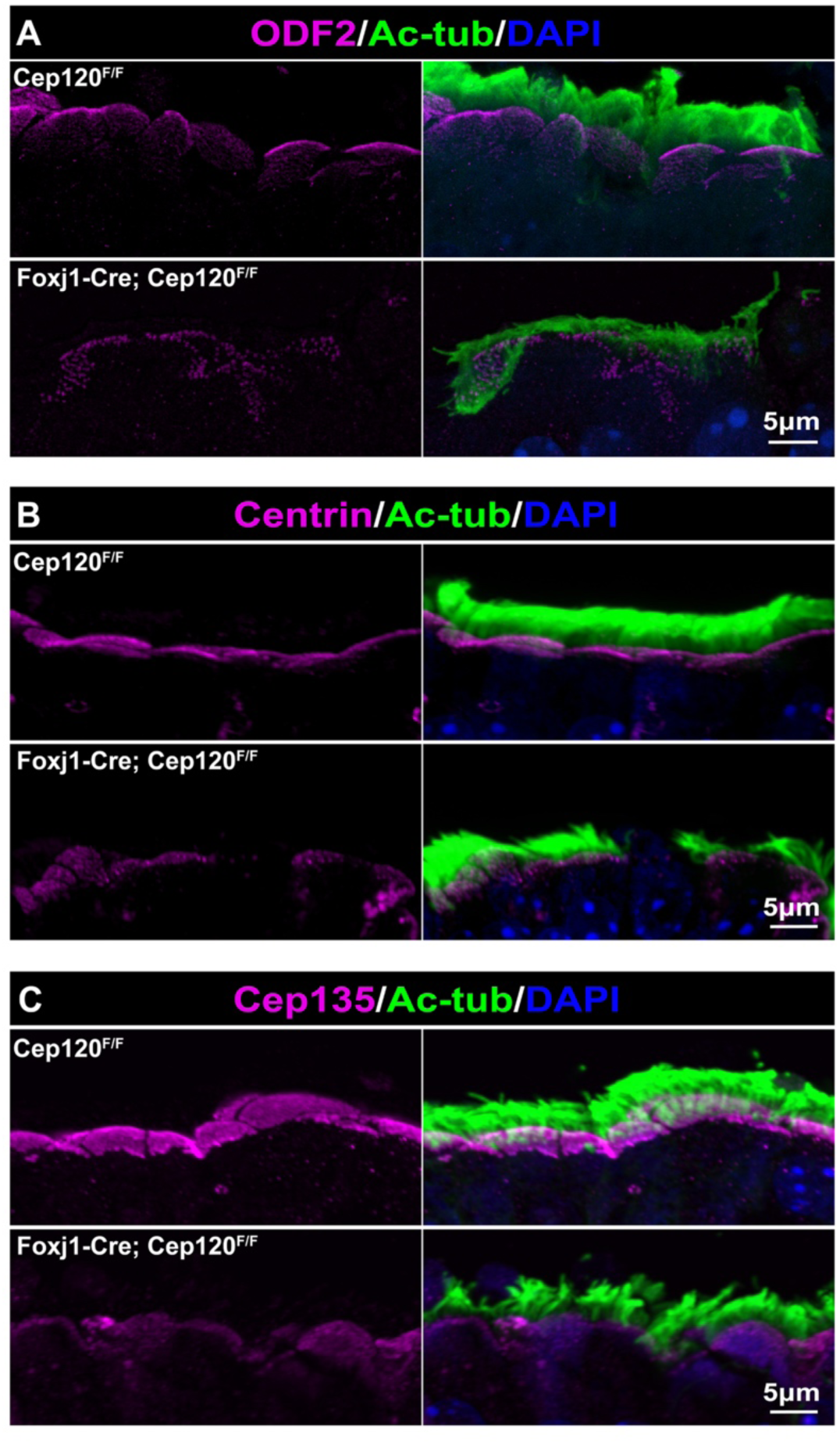
Conditional deletion of Cep120 *in vivo* disrupts apical localization of other basal body-associated proteins. Immunofluorescence staining of lung sections for basal foot component ODF2 (**A**), centrin (**B**) or Cep135 (**C**). Samples were co-stained for cilia (acetylated tubulin) and nuclei (DAPI).

**Table 1:** List of antibodies used in this study.

| **Primary Antibodies** | **Species** | **Source (Catalog number)** | **Dilution** |
|---|---|---|---|
| Acetylated α-tubulin (6-11B-1) | Mouse IgG2B | Sigma-Aldrich (T7451) | 1:4000 |
| Cep120 | Rat | Betleja *et al*, 2018 | 1:100-1:500 |
| Cep164 | Rabbit | Atlas Antibodies (HPA037606) | 1:100-1:500 |
| Cep135 | Rabbit | Abcam (ab75005) | 1:200-1:500 |
| Cep83 | Rabbit | Proteintech (26013-1-AP) | 1:500 |
| Centrin 20H5 | Mouse IgG2A | Millipore (04-1624) | 1:200-1:500 |
| Centriolin C9 | Mouse IgG1 | Santa Cruz (SC-365521) | 1:500 |
| CLCA1 | Rabbit | Proteintech (25291-1-AP) | 1:200 |
| Cre Recombinase | Rabbit | Cell Signaling (D7L7L) | 1:125 |
| FoxJ1 | Mouse IgG1 | Invitrogen (14-9965-82) | 1:200 |
| Ly6G (RB6-8C5) | Rat | Invitrogen (14-5931-82) | 1:200 |
| ODF2 | Rabbit | Sigma (HPA001874) | 1:200-1:500 |
| Muc5Ac | Mouse IgG1 | Novus (NBP2-15196) | 1:200 |
| Rootletin | Goat | Santa Cruz (sc-67824) | 1:500 |
| YM1-2 (EPR15263) | Rabbit | Abcam (ab192029) | 1:200 |
| ZO1 | Rat | Santa Cruz (sc-33725) | 1:500 |
| ZO1 | Rabbit | Invitrogen (61-7300) | 1:500 |
| **Secondary Antibodies** |  |  |  |
| AlexaFluor 488 goat anti-rabbit IgG (H+L) |  | Invitrogen (A11034) | 1:500 |
| AlexaFluor 594 goat anti-rabbit IgG (H+L) |  | Invitrogen (A11037) | 1:500 |
| AlexaFluor 647 goat anti-rabbit IgG (H+L) |  | Invitrogen (A21246) | 1:500 |
| AlexaFluor 647 goat anti-rat IgG (H+L) |  | Invitrogen (A21247) | 1:500 |
| AlexaFluor 488 goat anti-rat IgG (H+L) |  | Invitrogen (A11006) | 1:500 |
| AlexaFluor 488 goat anti-mouse IgG1 |  | Invitrogen (A21121) | 1:500 |
| AlexaFluor 647 goat anti-mouse IgG1 |  | Invitrogen (A21240) | 1:500 |
| AlexaFluor 488 goat anti-mouse IgG2A |  | Invitrogen (A21131) | 1:500 |
| AlexaFluor 647 goat anti-mouse IgG2B |  | Invitrogen (A21242) | 1:500 |
| AlexaFluor 594 goat anti-mouse IgG2B |  | Invitrogen ( A21145) | 1:500 |
| AlexaFluor 488 donkey anti-goat (H+L) |  | Invitrogen ( A21447) | 1:500 |
| AlexaFluor 594 donkey anti-rabbit (H+L) |  | Invitrogen (A21207) | 1:500 |
| Cy5 donkey anti-rat (H+L) |  | Jackson ImmunoResearch (712-175-150) | 1:500 |

